# Berbamine suppresses coronavirus infection and associated oxidative stress

**DOI:** 10.64898/2026.12.14.769367

**Authors:** Chuen-Fuk Chan, Naixin Lin, Jinchao Xing, Sromona Roy, Natalie E Netzler, Caiyun Li, Yijing Wang, Qian Wang, Peter R Shepherd, Shengjin Li, Jiufeng Sun, Rongxin Zhang, Jianbo Yue

## Abstract

Coronavirus infections cause tissue injury through viral replication and dysregulated host responses. Building on our previous identification of berbamine as an inhibitor of SARS-CoV-2 infection, we investigated its antiviral breadth and effects on inflammatory and oxidative stress responses. Berbamine inhibited ancestral SARS-CoV-2 and the Mu, Delta, and Omicron variants in Vero cells and reduced Wuhan and Omicron infection in air–liquid interface cultures of primary human bronchial epithelial cells. It also inhibited HCoV-OC43, HCoV-229E, and mouse hepatitis virus (MHV) in cellular models, while its structural analogs exhibited anti-MHV activity. Using MHV as a model for subsequent efficacy and mechanistic studies, we found that berbamine treatment initiated before or on the day of infection improved survival and attenuated liver injury in mice. In MHV-infected macrophages, berbamine reduced viral RNA abundance and infection-induced TNF-α and IL-10 expression. In MHV-infected primary hepatocytes, it enhanced antioxidant gene expression, attenuated NOX4 and NOS2 induction, and reduced intracellular oxidant accumulation. N-acetylcysteine also reduced MHV infection of primary hepatocytes, suggesting that redox regulation may contribute to viral inhibition. Together, these findings demonstrate berbamine’s antiviral activity across the coronaviruses tested and its protective effects in an MHV mouse model, accompanied by modulation of inflammatory and oxidative stress responses. These results support further evaluation of berbamine and its analogs as potential anticoronavirus agents.

## INTRODUCTION

Coronaviruses threaten both human and animal health ^1^. Severe acute respiratory syndrome coronavirus 2 (SARS-CoV-2), the causative agent of COVID-19, demonstrated the pandemic potential of this virus family ^2^. Endemic human coronaviruses, including OC43 and 229E, also contribute to respiratory disease and can cause serious illness in vulnerable populations ^3^. Animal coronaviruses cause substantial morbidity and mortality, as illustrated by outbreaks of porcine epidemic diarrhea ^4^. These diverse pathogens highlight the need for antiviral agents with activity across coronavirus species. Although nirmatrelvir/ritonavir and remdesivir provide effective treatment options for eligible patients with COVID-19 ^5–7^, their availability does not resolve the broader need for therapies against diverse human and animal coronaviruses.

Berbamine, a natural bisbenzylisoquinoline alkaloid, has demonstrated antiviral activity in several experimental systems. We previously showed that berbamine inhibits SARS-CoV-2 infection by disrupting transient receptor potential mucolipin (TRPML)-mediated endolysosomal trafficking of angiotensin-converting enzyme 2 (ACE2), thereby reducing its cell-surface availability ^8^. We also reported inhibition of Japanese encephalitis virus through disruption of TRPML-dependent trafficking of the low-density lipoprotein receptor (LDLR) ^9^. These findings identify host membrane trafficking as one mechanism underlying berbamine’s antiviral activity. Independent studies have identified additional mechanisms, including inhibition of SARS-CoV-2 spike-mediated membrane fusion ^10^ and suppression of intestinal infection through BNIP3-dependent blockade of autophagy ^11^. More recently, Sadhu and colleagues reported berbamine’s antiviral activity against several betacoronaviruses and SARS-CoV-2 variants, together with protective effects in hACE2-transgenic mice and changes in host antiviral gene expression ^12^. Collectively, these studies suggest that berbamine can interfere with coronavirus infection through multiple, potentially context-dependent mechanisms. However, the relative contributions of these mechanisms across viruses with different entry requirements, and the extent to which changes in inflammation and oxidative stress reflect direct host modulation or reduced viral burden, remain incompletely understood.

Inflammation and oxidative stress provide additional reasons to investigate berbamine beyond its effects on viral entry. In experimental MHV-3 infection, macrophage-derived reactive oxygen species promote NLRP3 inflammasome activation and IL-1β production, contributing to inflammatory liver injury ^13^. Earlier studies also linked disease susceptibility to macrophage activation rather than viral replication alone ^14^. These findings support evaluating viral suppression and protection from host-mediated injury as related but distinct outcomes. Whether berbamine reduces coronavirus infection while attenuating associated inflammatory and oxidative responses, and whether these effects extend beyond changes secondary to reduced viral burden, therefore warrants investigation.

Here, we evaluated berbamine against multiple strains of SARS-CoV-2 in Vero cells and against the Wuhan strain and Omicron variant in primary human bronchial epithelial cells (HBECs) differentiated at an air–liquid interface (ALI). We also evaluated berbamine against the betacoronaviruses human coronavirus OC43 (HCoV-OC43) and mouse hepatitis virus (MHV), and the alphacoronavirus human coronavirus 229E (HCoV-229E), and examined the antiviral activity of its structural analogs in selected infection models. We then examined whether berbamine improved survival and attenuated liver injury in MHV-infected mice. To explore host responses associated with its antiviral activity, we measured inflammatory cytokine expression in mouse livers and macrophages and assessed antioxidant gene expression and oxidative stress in primary hepatocytes. Together, these experiments define the scope of berbamine’s activity across the coronaviruses tested and investigate host-response changes that may contribute to its protective effects.

## RESULTS

### Berbamine inhibits SARS-CoV-2 variants in Vero cells and differentiated primary human airway epithelial cultures

Building on our previous findings that berbamine inhibits SARS-CoV-2 infection ^8^, we assessed its activity against additional viral variants and in differentiated primary human airway epithelial cultures. In Vero cells, berbamine at 20 μM nearly abolished plaque formation by the Wuhan strain and the Mu, Delta, and Omicron variants, whereas plaques were readily detected in vehicle-treated cultures (Figure 1A). Representative plaque assay images confirmed the marked reduction in Wuhan strain-induced plaques following berbamine treatment (Figure S1A).

**Figure 1.**
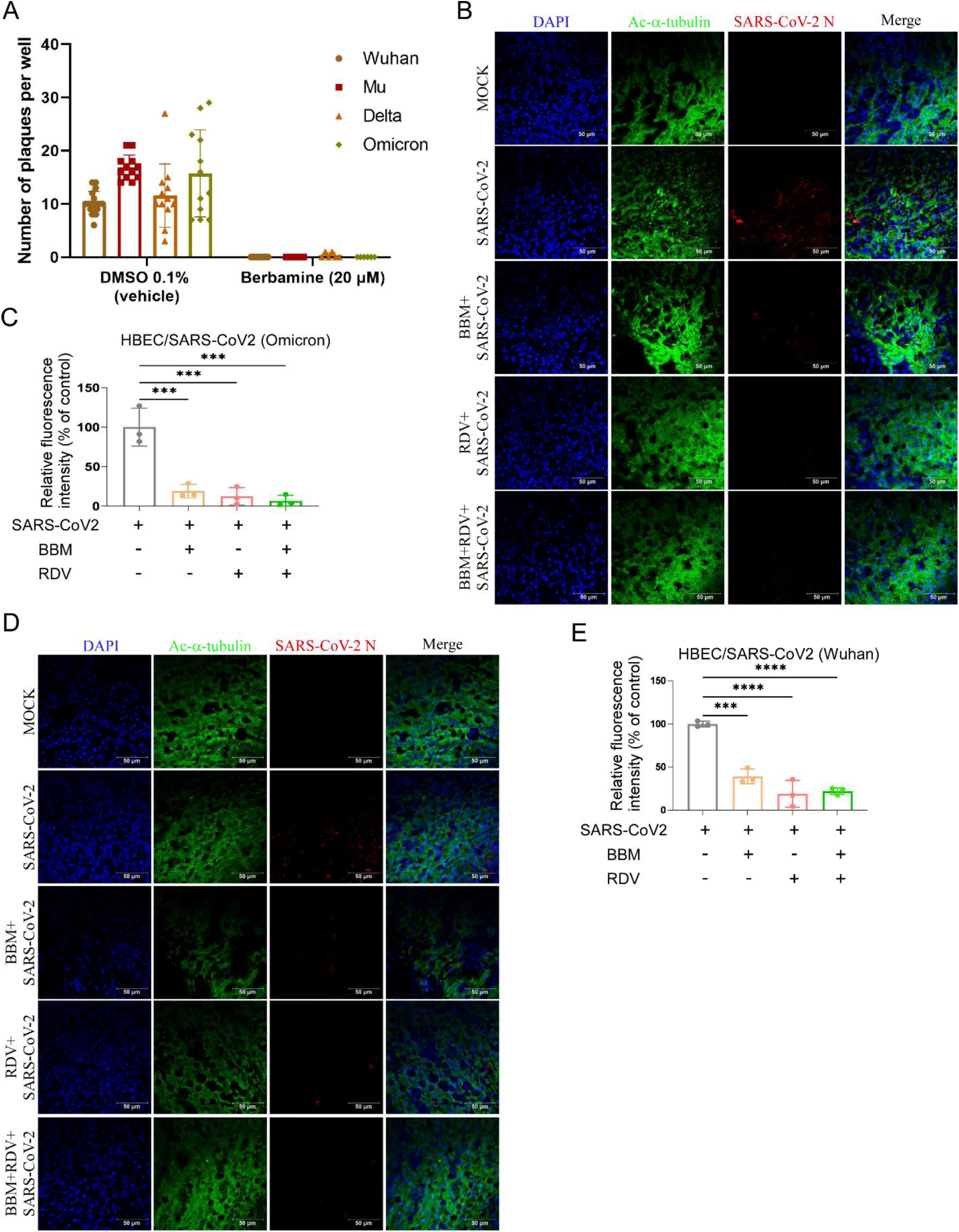
Berbamine inhibits SARS-CoV-2 variants in Vero cells and differentiated primary human bronchial epithelial cultures. (A) Quantification of plaques formed by the Wuhan strain and the Mu, Delta, and Omicron variants in Vero cells treated with vehicle (0.1% DMSO) or berbamine (20 μM). (B) Representative immunofluorescence images of differentiated primary HBEC cultures infected with Omicron and treated with berbamine (BBM) (10 μM), remdesivir (RDV) (1 μM), or both. Mock-infected cultures served as a negative control. Nuclei, ciliated cells, and viral antigen were visualized using DAPI (blue), acetylated α-tubulin staining (green), and SARS-CoV-2 nucleocapsid (N)-protein staining (red), respectively. (C) Quantification of N-protein fluorescence in the cultures shown in B, expressed as a percentage of the infected vehicle control. (D) Representative immunofluorescence images of Wuhan strain-infected HBEC cultures treated as indicated and stained as in B. (E) Quantification of N-protein fluorescence in the cultures shown in D, expressed as a percentage of the infected vehicle control. Scale bars, 50 μm. ***P < 0.001; ****P < 0.0001 for the indicated comparisons.

To assess berbamine’s antiviral activity in a more physiologically relevant model, we established primary HBEC cultures differentiated at an ALI (Figure S1B). Immunofluorescence staining confirmed the presence of acetylated α-tubulin-positive ciliated cells and ACE2 expression in these cultures (Figure S1C). We then infected primary HBEC cultures with either Omicron or the Wuhan strain and assessed infection by staining for viral nucleocapsid (N) protein. Berbamine significantly reduced N-protein fluorescence to approximately 20% and 40% of the corresponding infected vehicle controls in Omicron- and Wuhan-infected cultures, respectively (Figure 1B–E). Remdesivir, included as an antiviral comparator ^6^, also significantly reduced viral staining in both models. Combined treatment reduced N-protein fluorescence relative to the infected controls but did not demonstrate a clear additional benefit over either compound alone. These findings support berbamine’s antiviral activity against both strains in differentiated primary HBEC cultures.

To determine whether this antiviral activity extended to its structural analog, we tested isotetrandrine in Omicron-infected primary HBECs differentiated at an ALI. Isotetrandrine significantly reduced N-protein fluorescence to approximately 60% of the infected vehicle control, demonstrating its antiviral activity in this model (Figure S1D).

Together, these results demonstrate that berbamine inhibits the SARS-CoV-2 variants tested in Vero cells and both Wuhan and Omicron infection in ALI-differentiated primary HBECs. The antiviral activity of isotetrandrine in primary HBECs further supports the evaluation of this compound class as potential anticoronavirus agents.

### Berbamine inhibits coronavirus infection across epithelial, fibroblast, and macrophage models

Having established berbamine’s activity against SARS-CoV-2, we next investigated whether it extended to other coronaviruses. We evaluated HCoV-OC43 and HCoV-229E in human lung epithelial H1299 cells and MHV in murine fibroblast 17Cl-1 cells, extending our analysis to the alphacoronavirus HCoV-229E and the betacoronaviruses HCoV-OC43 and MHV. Berbamine inhibited HCoV-OC43 and HCoV-229E infection in a concentration-dependent manner, with IC₅₀ values of 0.055 and 0.290 μM, respectively (Figure 2A,B). Its CC₅₀ in H1299 cells was 23.55 μM (Figure S2B), yielding apparent selectivity indices (CC₅₀/IC₅₀) of approximately 428 and 81, respectively. These results indicate that antiviral activity occurred at concentrations substantially below those associated with reduced cell viability.

**Figure 2.**
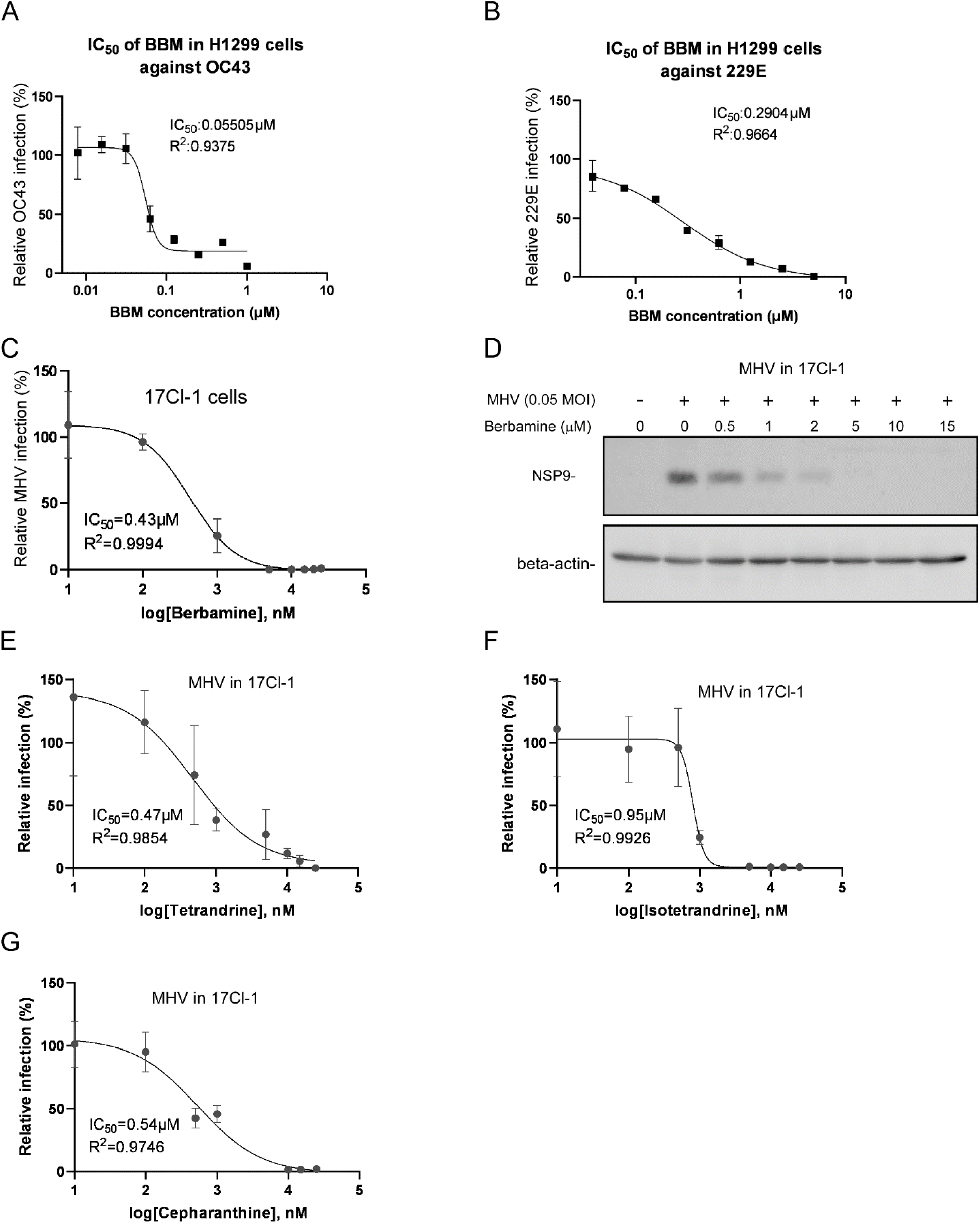
Berbamine and related compounds inhibit coronavirus infection. (A, B) Concentration–response curves showing the effects of berbamine on HCoV-OC43 (A) and HCoV-229E (B) infection in H1299 cells. The estimated half-maximal inhibitory concentrations (IC₅₀) were 0.055 and 0.290 μM, respectively. (C) Concentration-dependent inhibition of MHV infection by berbamine in 17Cl-1 cells, with an estimated IC₅₀ of 0.43 μM. (D) Representative immunoblot showing MHV nonstructural protein 9 (NSP9) abundance in uninfected and infected 17Cl-1 cells under the indicated berbamine concentrations. β-Actin served as the loading control. (E–G) Concentration–response curves for tetrandrine (E), isotetrandrine (F), and cepharanthine (G) against MHV infection in 17Cl-1 cells, with estimated IC₅₀ values of 0.47, 0.95, and 0.54 μM, respectively. Curves represent fitted concentration–response relationships. Data are presented as mean ± SD from 3 independent experiments.

Berbamine also inhibited MHV infection in 17Cl-1 cells, with an IC₅₀ of 0.43 μM (Figure 2C). Consistent with this result, immunoblotting showed a concentration-dependent reduction in viral nonstructural protein 9 (NSP9), while β-actin levels remained relatively stable (Figure 2D). The CC₅₀ in these cells was 13.03 μM, corresponding to an apparent selectivity index of approximately 30 (Figure S2A). Thus, both the infection assay and viral protein analysis supported berbamine’s anti-MHV activity.

To assess whether this activity was shared by its structural analogs, we tested tetrandrine, isotetrandrine, and cepharanthine against MHV in 17Cl-1 cells. All three compounds inhibited infection in a concentration-dependent manner, with IC₅₀ values of 0.47, 0.95, and 0.54 μM, respectively (Figure 2E–G). These findings extend the antiviral activity observed for isotetrandrine in primary airway cultures (Figure S1D) to the MHV model and identify additional structural analogs with anti-MHV activity.

Finally, we examined whether berbamine retained activity in immortalized bone marrow-derived macrophages (iBMDMs), providing an immune-cell context distinct from the epithelial and fibroblast models. Berbamine reduced MHV infection with an IC₅₀ of 1.955 μM (Figure S2D). However, its CC₅₀ in iBMDMs was 5.5 μM (Figure S2C), yielding an apparent selectivity index of approximately 2.8. This narrower separation indicates that cytotoxicity may contribute to the reduction in infection at higher concentrations and warrants caution when interpreting the macrophage results.

Together, these findings demonstrate berbamine’s antiviral activity against the human and murine coronaviruses tested, with substantially greater apparent selectivity in H1299 and 17Cl-1 cells than in iBMDMs. The activity of three structural analogs against MHV further supports investigating this compound class for anticoronavirus activity.

### Berbamine improves survival and attenuates liver injury in MHV-infected mice

To determine whether the antiviral activity observed in vitro translated into protection against coronavirus-associated disease in vivo, we evaluated berbamine in mice challenged with 500 plaque-forming units (PFU) of MHV. Two dosing schedules were examined: treatment initiated one day before infection and continued through day 5 (Figure S3A), and treatment initiated 1 h after infection and continued through day 5 (Figure 3A). Remdesivir was included as an antiviral comparator ^6^, and the combination was assessed alongside the individual treatments.

**Figure 3.**
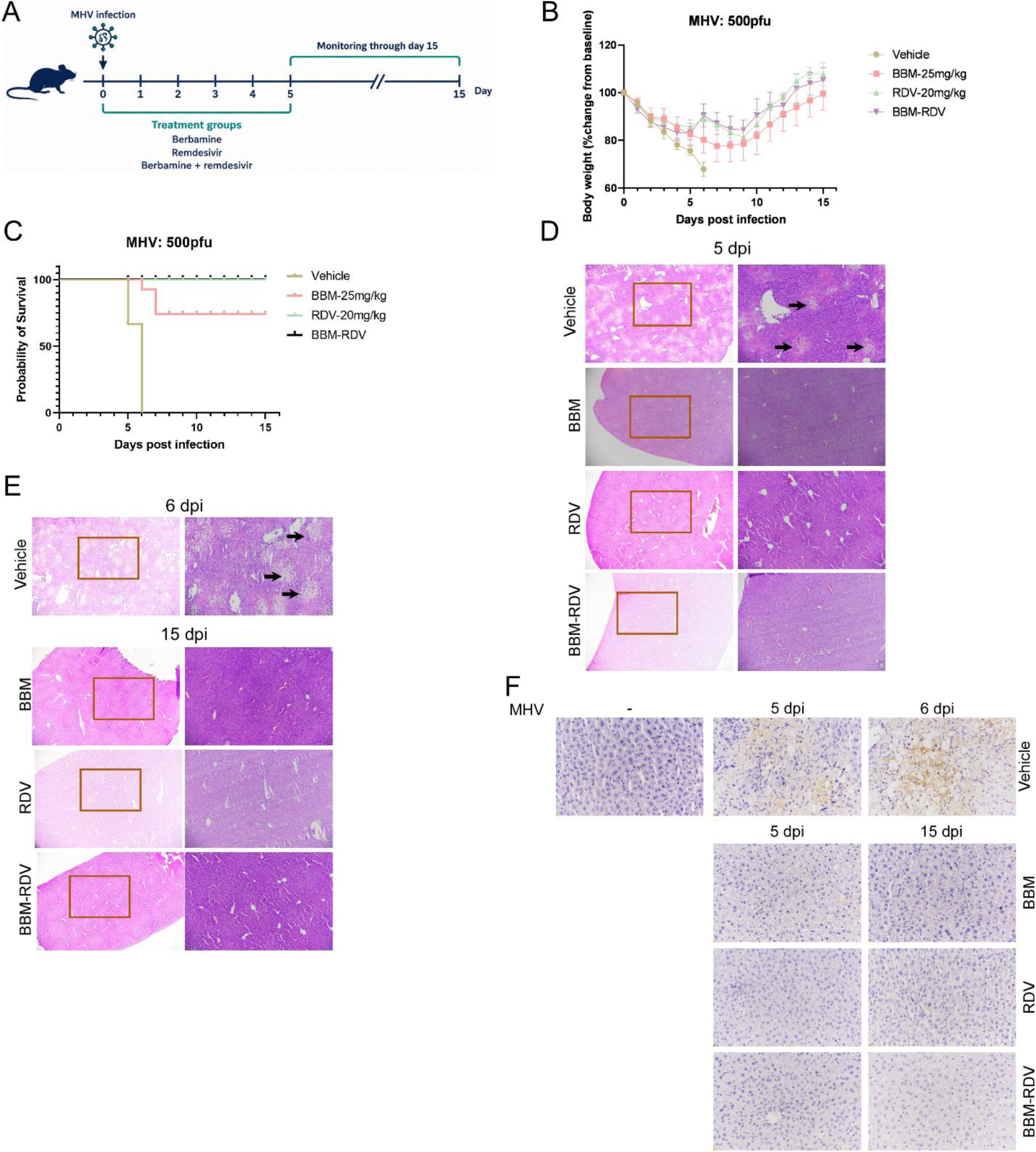
Berbamine improves survival and attenuates liver injury in MHV-infected mice when treatment begins after infection. (A) Experimental timeline. Mice were challenged with 500 PFU of MHV on day 0 and treated with vehicle, berbamine (BBM; 25 mg/kg), remdesivir (RDV; 20 mg/kg), or their combination from day 0 through day 5. Animals were monitored through day 15. (B) Body weight expressed as a percentage of baseline. Measurements after deaths reflect surviving animals. (C) Kaplan–Meier survival curves for the indicated groups. (D) Representative H&E-stained liver sections collected at 5 days post-infection (dpi). Boxed regions in the left panels are shown at higher magnification in the right panels. Arrows indicate areas of hepatic injury. (E) Representative H&E-stained liver sections from vehicle-treated mice collected at the terminal stage of disease at approximately 6 dpi and treated survivors collected at 15 dpi. Boxed regions are shown at higher magnification; arrows indicate areas of injury. These samples represent different collection time points. (F) Representative fibrinogen immunohistochemistry in liver sections from an uninfected control, vehicle-treated infected mice at 5 and 6 dpi, and treated infected mice at 5 and 15 dpi. Brown staining indicates fibrinogen immunoreactivity.

In the pretreatment experiment, mice received berbamine at 15 mg/kg, remdesivir at 20 mg/kg, or both. Vehicle-treated mice developed progressive weight loss, reaching approximately 70% of baseline body weight, and all reached the humane endpoint (<75% of baseline body weight) by approximately day 7. Berbamine-treated mice initially lost weight, but survivors subsequently recovered toward baseline; the remdesivir and combination groups also showed recovery (Figure S3B). Survival was approximately 80% with berbamine and 100% with remdesivir or the combination, compared with 0% in the vehicle group (Figure S3C). Representative gross liver images showed extensive pale, mottled lesions in vehicle-treated animals, whereas livers from the treatment groups exhibited fewer visible lesions (Figure S3D). These findings support a protective effect of berbamine when administration begins before infection.

We next assessed whether protection was maintained when treatment was initiated after infection, using berbamine at 25 mg/kg, remdesivir at 20 mg/kg, or both (Figure 3A). Vehicle-treated mice developed substantial weight loss and complete mortality by approximately day 6. In contrast, surviving berbamine-treated mice recovered from the initial weight loss and returned to approximately baseline body weight by day 15. The remdesivir and combination groups also recovered (Figure 3B). Survival was approximately 75% with berbamine and 100% with remdesivir or the combination (Figure 3C), indicating that protection did not require treatment to begin before infection.

To determine whether improved survival was accompanied by reduced liver injury, we examined liver sections by H&E staining. At 5 days post-infection (dpi), vehicle-treated mice exhibited extensive lesions and disrupted hepatic architecture, whereas the berbamine, remdesivir, and combination groups showed fewer lesions and better-preserved architecture (Figure 3D). At later endpoints, marked hepatic injury was evident in vehicle-treated mice collected at the terminal stage of disease, around 6 dpi, while liver architecture remained relatively preserved in treated survivors examined at 15 dpi (Figure 3E). These endpoint samples document the contrasting disease outcomes but do not constitute a time-matched comparison. Consistent with the histological findings, fibrinogen immunostaining was more pronounced in vehicle-treated infected livers than in the uninfected control, particularly at 6 dpi, and was less prominent in treated animals at the corresponding sampling points shown (Figure 3F).

Together, these results demonstrate that berbamine improves survival and attenuates MHV-associated liver injury when administration begins before or on the day of infection. The combination did not provide an observable additional survival benefit over remdesivir alone under the conditions tested.

### Berbamine reduces MHV RNA abundance and modulates infection-associated cytokine expression in vivo and in vitro

Having established that berbamine improves survival and attenuates MHV-associated liver injury, we next investigated whether these outcomes were accompanied by changes in viral RNA abundance and inflammatory responses. We measured hepatic MHV nucleocapsid (N) RNA and transcripts encoding TNF-α and IL-10 to assess viral burden alongside proinflammatory and immunoregulatory responses, respectively.

At 5 dpi, hepatic MHV-N RNA abundance did not differ significantly between the vehicle and treatment groups, despite lower mean values in the remdesivir and combination groups (Figure 4A). Similarly, neither berbamine nor the other treatments significantly reduced TNF-α or IL-10 transcript levels relative to vehicle at this time point; IL-10 expression was significantly higher in the berbamine group (Figure 4B). Thus, berbamine did not uniformly suppress hepatic cytokine expression during the early phase examined.

**Figure 4.**
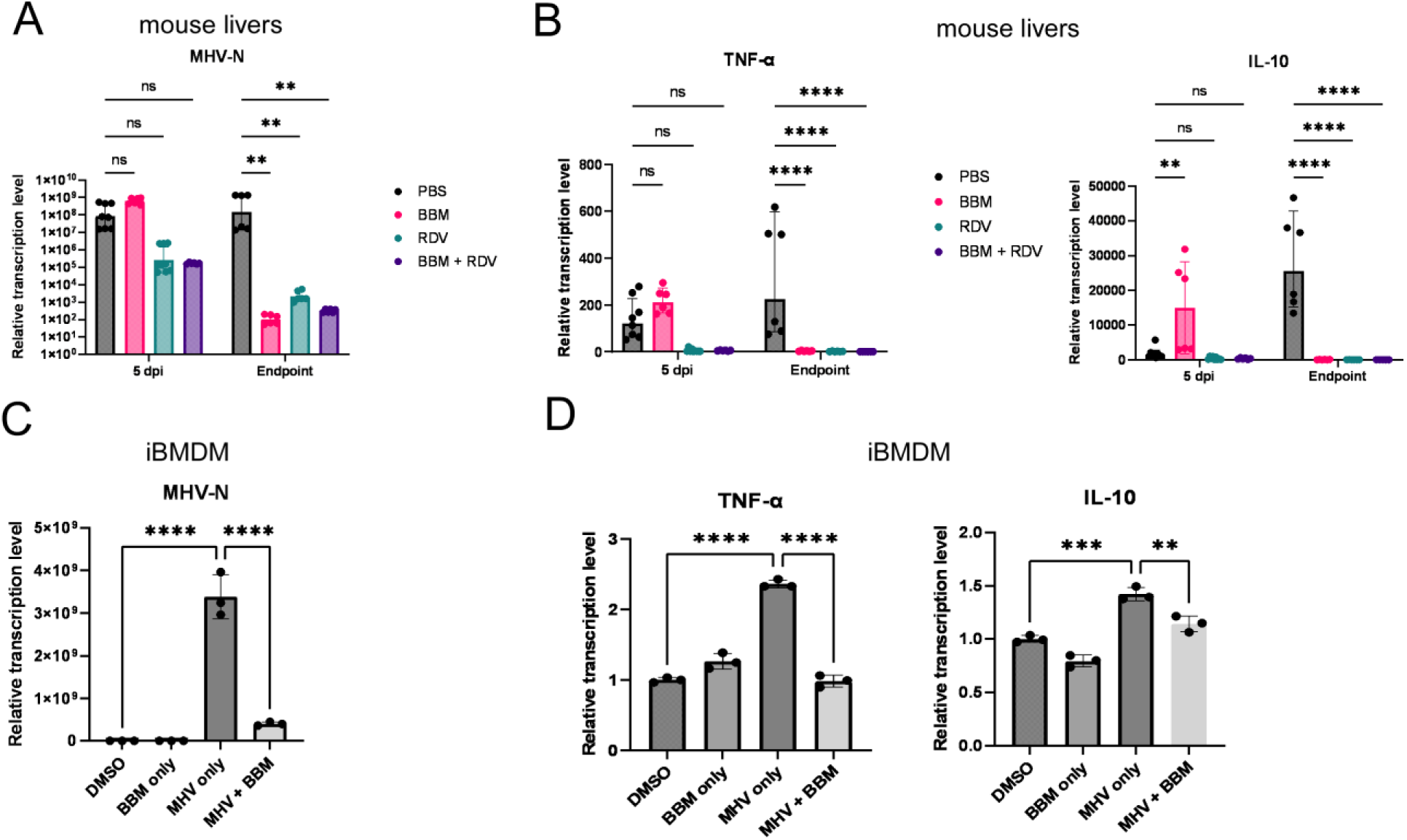
Berbamine modulates MHV RNA abundance and infection-associated cytokine expression in mouse livers and macrophages. (A,B) Relative abundance of MHV-N RNA (A) and TNF-α and IL-10 transcripts (B) in livers from MHV-infected mice treated with vehicle (PBS), berbamine (BBM), remdesivir (RDV), or BBM + RDV. Livers were collected at 5 days post-infection (dpi) and at the respective endpoints: approximately 6 dpi for vehicle-treated mice at the terminal stage of disease, and 15 dpi for treated survivors. Endpoint comparisons therefore involve different collection times. Group sizes at 5 dpi were PBS, n = 3; BBM, n = 2; RDV, n = 3; BBM + RDV, n = 2. Group sizes at the endpoints were n = 2 for each group. Each dot represents an individual measurement. (C,D) Relative abundance of MHV-N RNA (C) and TNF-α and IL-10 transcripts (D) in iBMDM treated with vehicle (DMSO) or BBM (5 µM), with or without MHV infection (MOI = 0.1). Data are presented as mean ± SD. Statistical significance was determined by one-way ANOVA. **P < 0.01; ***P < 0.001; ****P < 0.0001; ns, not significant, for the indicated comparisons.

At the respective collection endpoints, MHV-N RNA abundance and TNF-α and IL-10 transcript levels were substantially lower in all treatment groups than in vehicle-treated mice (Figure 4A,B). However, vehicle samples were collected at the terminal stage of disease, whereas samples from treated survivors were collected later. These differences therefore reflect contrasting disease outcomes and sampling times and cannot independently establish a direct effect of berbamine on hepatic cytokine expression.

To examine the relationship between infection and cytokine responses under controlled culture conditions, we next assessed MHV-infected iBMDMs. MHV infection markedly increased MHV-N RNA abundance, which was substantially reduced by berbamine treatment (Figure 4C). Infection also increased TNF-α and IL-10 transcript levels. Berbamine reduced both responses, bringing TNF-α expression close to the uninfected control level and partially reducing IL-10 expression (Figure 4D). Berbamine alone did not reproduce the cytokine increases observed following infection.

Together, these findings associate berbamine treatment with reduced MHV RNA abundance and attenuation of infection-induced cytokine responses in macrophages. The liver data further indicate that its effects on host responses vary with disease stage. These results do not distinguish direct cytokine modulation from changes secondary to reduced infection, and the macrophage findings should also be interpreted alongside the narrower cytotoxicity margin observed in this model. We therefore next examined oxidative stress as another host response potentially associated with berbamine-mediated protection

### Berbamine enhances antioxidant gene expression and attenuates MHV-associated oxidative stress in primary hepatocytes

Previous studies have linked coronavirus infection to impaired antioxidant defenses and demonstrated antiviral activity of compounds that modulate antioxidant-response pathways ^15–17^. Our earlier work established that berbamine inhibits SARS-CoV-2 infection by disrupting TRPML-mediated endolysosomal trafficking of ACE2 ^8^. To explore an additional host response associated with its antiviral activity, we examined redox regulation in MHV-infected primary hepatocytes.

We first measured the expression of genes involved in antioxidant defense. In MHV-infected primary hepatocytes, berbamine significantly increased SOD1, SOD2, SOD3, and catalase transcript levels relative to infection alone (Figure 5A–D). Berbamine also increased GPX4 and SLC7A11 expression, consistent with enhanced expression of components supporting glutathione-dependent antioxidant defense (Figure 5E,F). Several antioxidant genes were also elevated in uninfected hepatocytes treated with berbamine, suggesting that their induction was not solely secondary to reduced infection. Conversely, MHV infection increased NOX4 and NOS2 expression, and berbamine significantly attenuated both responses (Figure 5G,H).

**Figure 5.**
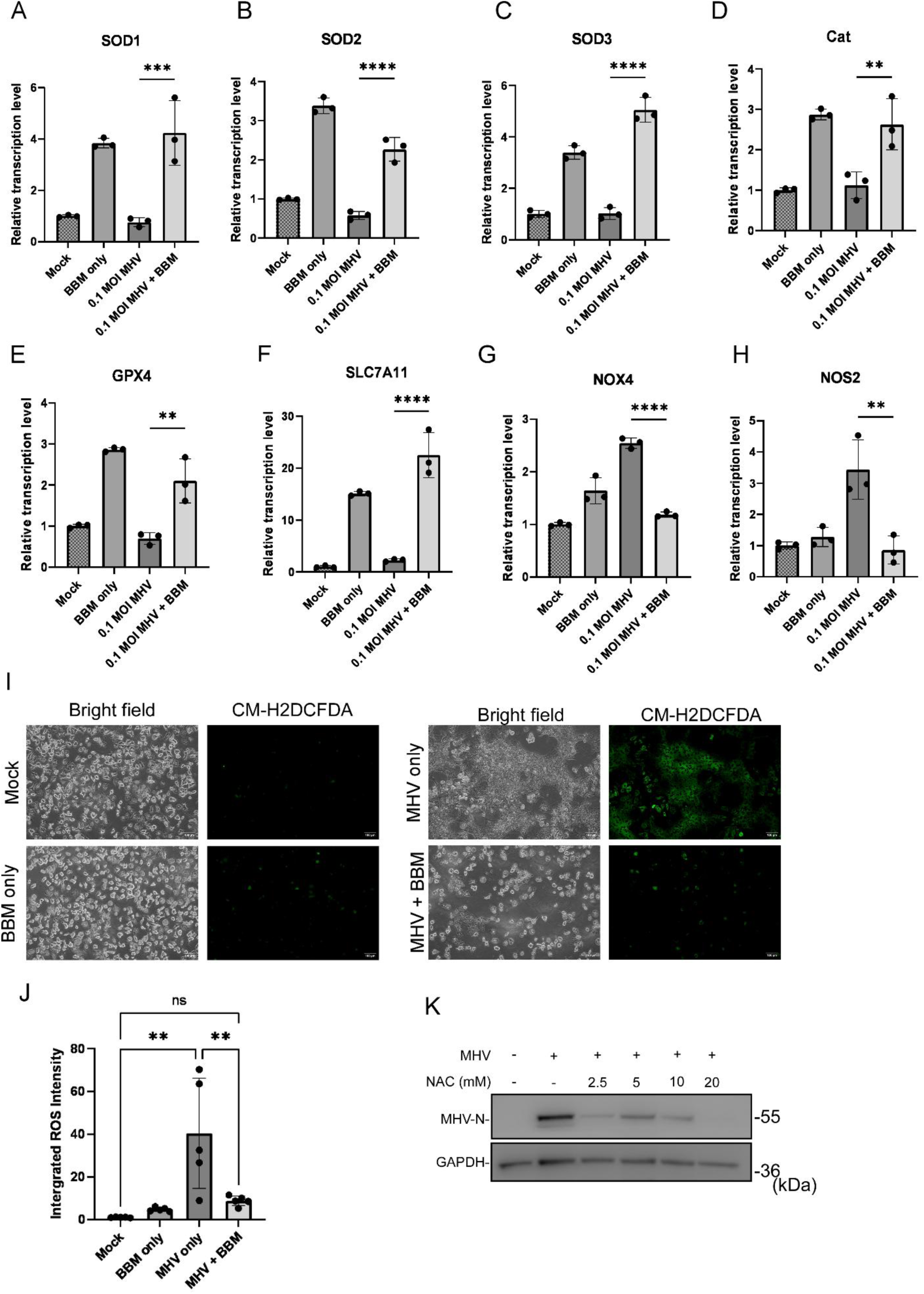
Berbamine enhances antioxidant gene expression and attenuates MHV-associated oxidative stress in primary hepatocytes. (A–H) Relative transcript levels of SOD1 (A), SOD2 (B), SOD3 (C), catalase (Cat; D), GPX4 (E), SLC7A11 (F), NOX4 (G), and NOS2 (H) in mock-infected or MHV-infected (MOI = 0.1) primary hepatocytes, with DMSO or berbamine (BBM; 10 µM). (I) Representative bright-field and fluorescence images of hepatocytes stained with CM-H₂DCFDA to assess intracellular oxidation under the indicated conditions. (J) Quantification of integrated CM-H₂DCFDA fluorescence intensity from the images in I. (K) Immunoblots of MHV N protein in infected hepatocytes treated with the indicated concentrations of NAC. GAPDH served as the loading control; molecular masses are indicated in kDa. Data are presented as mean ± SD from three independent biological experiments, each performed in triplicate. Statistical significance was determined by one-way ANOVA. **P < 0.01; ***P < 0.001; ****P < 0.0001; ns, not significant, for the indicated comparisons.

To determine whether these transcriptional changes were accompanied by reduced intracellular oxidant accumulation, we assessed CM-H₂DCFDA fluorescence. MHV infection markedly increased fluorescence in primary hepatocytes, whereas berbamine substantially reduced this response (Figure 5I, J). Fluorescence in berbamine-treated infected hepatocytes was not significantly different from that in mock-infected controls. These results support attenuation of infection-associated oxidative stress, although this assay does not identify the specific reactive species or their cellular sources.

We next examined whether a redox-modulating intervention could similarly inhibit MHV infection. Treatment with N-acetylcysteine (NAC) reduced MHV N-protein abundance in primary hepatocytes (Figure 5K), providing complementary evidence that infection is sensitive to pharmacological modulation of cellular redox status. Berbamine also markedly reduced MHV-N RNA abundance at both 8 and 18 hours after infection at MOIs of 0.1 and 0.5 (Figure S4), confirming its antiviral activity in primary hepatocytes across the conditions examined.

Together, these findings show that berbamine enhances antioxidant gene expression and reduces MHV-associated oxidative stress in primary hepatocytes. The accompanying reduction in viral RNA and the inhibitory effect of NAC support a possible contribution of redox regulation to its antiviral activity. However, these experiments do not establish whether reduced oxidative stress directly mediates viral inhibition or is partly a consequence of reduced infection.

### Berbamine tolerability in mice at 30 and 50 mg/kg

Having observed protective effects of berbamine at 15 and 25 mg/kg in MHV-infected mice, we next assessed tolerability at higher doses to inform further preclinical evaluation. Mice received berbamine at 30 or 50 mg/kg, and body weight, organ weight indices, and selected biochemical markers were monitored (Figures S5 and 6).

At 30 mg/kg, berbamine-treated mice maintained body weight during the initial observation period and subsequently gained weight along a trajectory similar to that of controls. By day 28, body weight had increased by approximately 5–7% in both groups, with no sustained treatment-associated weight loss (Figure S5A). The weight indices of the liver, lung, kidney, stomach, heart, and spleen were broadly comparable between groups (Figure S5B). Biochemical analysis revealed no statistically significant differences in aspartate aminotransferase (AST), alanine aminotransferase (ALT), or the reported AST ratio. However, alkaline phosphatase (ALP) was significantly lower in berbamine-treated mice than in controls (Figure S5C).

At 50 mg/kg, treated and control mice showed similar progressive weight gain throughout the 28-day observation period, reaching approximately 116% of baseline body weight (Figure 6A). Organ weight indices were broadly comparable between groups (Figure 6B). No statistically significant differences were detected in ALT, AST, the reported AST ratio, ALP, or blood urea nitrogen (BUN), providing no evidence of treatment-associated elevations in the hepatic and renal biochemical markers assessed (Figure 6C).

**Figure 6.**
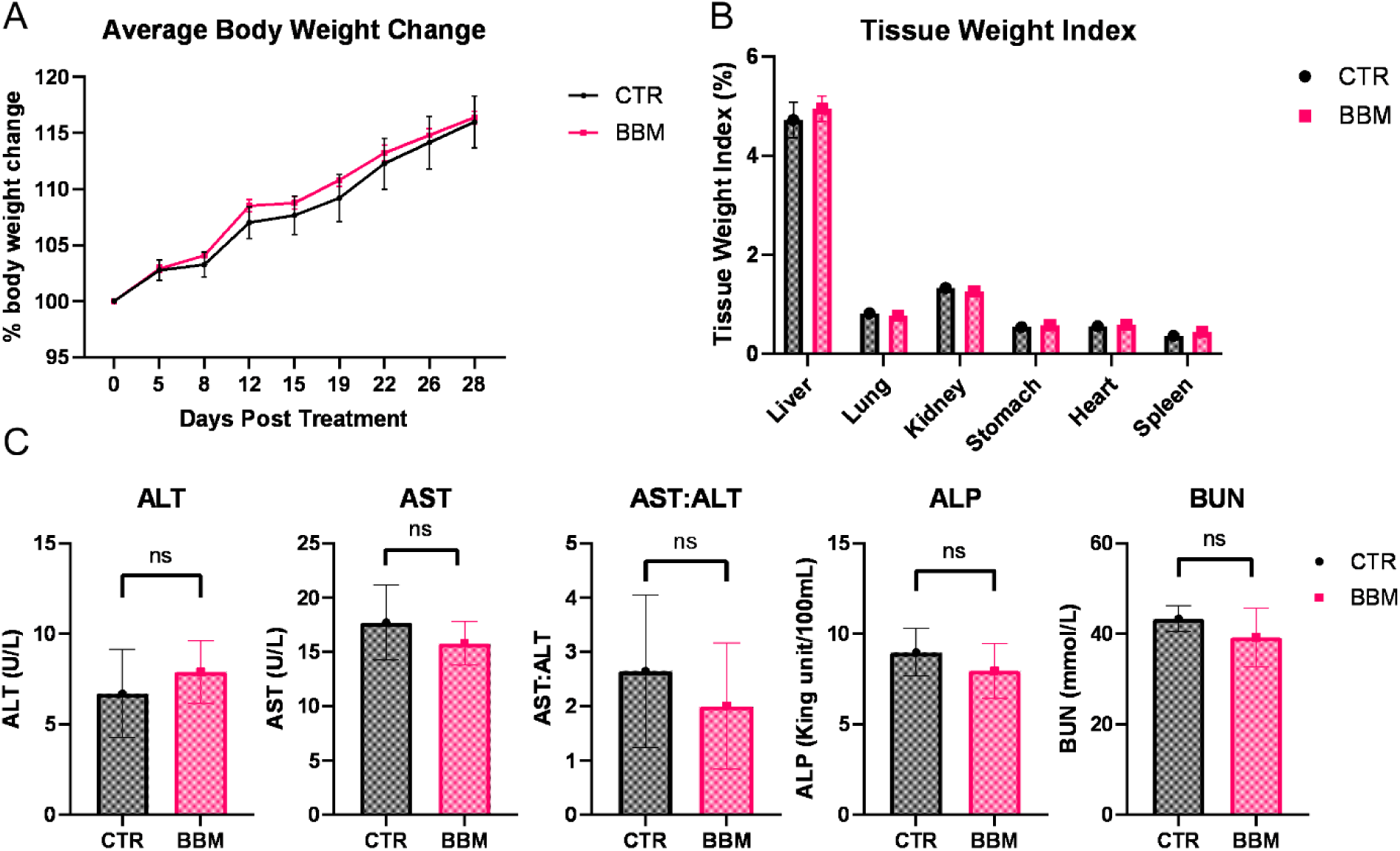
Tolerability assessment of berbamine at 50 mg/kg in mice. C57BL/6 mice received berbamine (BBM; 50 mg/kg) or PBS (CTR) by intraperitoneal injection once daily for 28 days. (A) Body weight, expressed as a percentage of baseline, during the 28-day treatment period; body weight was measured twice a week. (B) Organ weight indices of the liver, lung, kidney, stomach, heart, and spleen, calculated as organ weight/body weight × 100%. (C) Serum levels of ALT, AST, the AST ratio, and ALP, and plasma levels of BUN, measured after 28 days of treatment. Data are presented as mean ± SD (CTR, n = 5; BBM, n = 6). Groups were compared using an unpaired two-tailed t-test; ns, not significant.

Together, these findings support berbamine tolerability at doses above those used in the MHV efficacy experiments, within the observation periods and endpoints examined. The reduction in ALP at 30 mg/kg warrants further characterization. These limited assessments do not establish a comprehensive safety profile or an exposure-based therapeutic margin.

## DISCUSSION

This study shows that berbamine inhibits multiple coronaviruses and protects mice from MHV-associated disease, and it examines the host responses that accompany this protection. Berbamine reduced SARS-CoV-2 plaque formation in Vero cells and N-protein staining in differentiated primary HBECs (Figures 1 and S1). It also inhibited HCoV-OC43, HCoV-229E, and MHV in H1299 and 17Cl-1 cells, with IC₅₀ values of 0.055, 0.290, and 0.43 µM, respectively (Figure 2A– C). Three analogs were active against MHV (Figure 2E–G). In mice, berbamine improved survival and attenuated liver injury when given before infection (Figure S3) or on the day of infection (Figures 3 and 4). In macrophages and primary hepatocytes, it reduced viral RNA and altered cytokine, antioxidant-gene, and oxidation-sensitive fluorescence responses (Figures 4C, 4D, 5, and S4). Tolerability was acceptable at 30 and 50 mg/kg within the endpoints examined (Figures S5 and 6).

Previous work has implicated altered TRPML-dependent trafficking of ACE2 and LDLR in SARS-CoV-2 ^8^ and Japanese encephalitis virus infection ^9^, endolysosomal trafficking and autophagy in anti-flavivirus activity ^18^, inhibition of spike-mediated membrane fusion ^10^, and BNIP3-dependent autophagy blockade ^11^. Protective effects have also been reported in SARS-CoV-2-infected hACE2-transgenic mice ^12^ and PEDV-infected piglets ^19^. Our findings extend this evidence to differentiated human airway cultures (Figures 1B–E, S1C, and S1D) and an MHV hepatic disease model (Figure 5), but they do not show that these entry-related mechanisms account for the effects observed here.

The activity of tetrandrine, isotetrandrine, and cepharanthine against MHV supports investigation of this compound class, but not a shared mechanism (Figure 2). Tetrandrine, fangchinoline, and cepharanthine inhibit HCoV-OC43 ^20^; related compounds are active against flaviviruses ^18^ and influenza virus ^21^, and tetrandrine has broad antiviral activity through disrupted spike priming ^22^. A comparison of cepharanthine-related compounds found differing potencies between authentic SARS-CoV-2 and pseudotyped-virus assays ^23^, which underscores the importance of experimental context. Similarly, the narrow selectivity index in iBMDMs (∼2.8; Figure S2C, 2D) means antiviral activity there must be interpreted together with cell-specific toxicity.

The relationship between viral inhibition and tissue protection also needs careful interpretation. At 5 dpi, hepatic pathology was improved (Figure 3D), but MHV-N RNA was not significantly reduced (Figure 4A). A single RNA measurement cannot resolve earlier differences in infection or infectious virus production, so this result does not establish protection independent of viral inhibition. Endpoint comparisons are confounded by the different sampling times of terminally ill controls (∼6 dpi) and treated survivors (15 dpi) (Figures 3E, 3F, 4A, and 4B). Previous MHV-3 studies associated disease susceptibility with macrophage activation and ROS-dependent NLRP3 activation ^13,14^. These studies used a different strain, but they support treating viral inhibition and limitation of host-mediated injury as related rather than interchangeable outcomes. Our cytokine data are more consistent with context-dependent modulation than with uniform suppression: hepatic TNF-α was not reduced at 5 dpi and IL-10 was increased (Figure 4B), whereas both transcripts decreased in treated macrophages (Figure 4D). Because the macrophage changes coincided with reduced viral RNA, they cannot independently establish direct immunomodulation.

In primary hepatocytes, berbamine increased SOD1–3, Cat, GPX4, and SLC7A11 transcripts, attenuated infection-induced NOX4 and NOS2, and reduced CM-H₂DCFDA fluorescence (Figure 5A–J). Berbamine also reduced viral RNA across MOIs and time points (Figure S4). Berbamine has been reported to promote NRF2 nuclear translocation and enhance antioxidant defenses in steatotic HepG2 cells ^24^. It also reduces oxidative stress in myocardial ischemia–reperfusion injury in an AMPK- and NRF2-dependent manner ^25^, and it alleviates acetaminophen-induced liver injury through GCLC engagement and NRF2/GPX4-related pathways ^26^. Related alkaloids show similar effects: cepharanthine acts in an NRF2-dependent manner in LPS-stimulated macrophages and DSS colitis ^27^, and tetrandrine increases SOD and glutathione measures in hyperoxia-induced lung injury ^28^. In viral models, SARS-CoV-2 suppresses NRF2-dependent responses in airway epithelium and mouse lungs ^29^, NRF2 agonists display antiviral and anti-inflammatory activity ^16^, and cepharanthine inhibits equid herpesvirus 8 through an HO-1-dependent mechanism ^30^. These studies make our hepatocyte responses pharmacologically plausible. However, they differ in compound, virus, and cellular context, and none establishes an NRF2- or HO-1-dependent mechanism for berbamine in MHV-infected hepatocytes. Our data also do not show that redox modulation accounts for the activity observed in human airway cultures.

Several caveats apply to the redox findings. Increased antioxidant-related transcripts do not establish increased enzyme activity, glutathione availability, or ferroptosis inhibition, and reduced NOX4 and NOS2 expression does not show that these enzymes underlie the altered fluorescence. ROS comprise chemically distinct species with roles ranging from signaling to damage ^31,32^, and CM-H₂DCFDA fluorescence identifies neither the species nor their sources ^33^. NAC reduced MHV N-protein abundance (Figure 5K), but its multiple actions, including supporting glutathione synthesis and reducing thiols, preclude attribution to ROS scavenging alone ^34^. The data are compatible with three possibilities: antioxidant responses contribute to viral inhibition, reduced infection secondarily alleviates oxidative stress, or berbamine acts on both through parallel processes. Antioxidant gene induction in uninfected hepatocytes indicates that the response is not entirely secondary to reduced infection, but it does not establish a contribution to the antiviral phenotype. The relationship with lysosomal signaling also warrants caution. TRPML1 senses oxidants and couples them to TFEB activation and autophagy ^35^, so the reduced fluorescence here cannot simply be attributed to the previously reported effects on TRPML-dependent trafficking ^8,9,35^. Because TRPML activity, TFEB localization, and lysosomal function were not assessed in hepatocytes, this link remains a hypothesis.

Several limitations constrain translational interpretation. MHV-associated hepatic disease does not reproduce SARS-CoV-2 respiratory infection, and treatment before or shortly after inoculation does not establish efficacy against established disease. Efficacy experiments used only female C57BL/6 mice and intraperitoneal dosing. Berbamine and remdesivir were given at different frequencies, so their efficacy cannot be compared as matched exposures. Combination treatment gave no additional survival benefit over remdesivir alone, although near-complete survival with remdesivir limits the ability to detect one. Hepatic RNA measurements were based on small group sizes, and the tolerability assessments do not establish a comprehensive safety profile or exposure-based therapeutic margin (Figures 3, S3, 4A, and 4B). In conclusion, berbamine inhibited the coronaviruses examined and improved outcomes in MHV-associated hepatic disease, accompanied by altered cytokine and redox-related responses. The causal relationship between viral inhibition, redox regulation, and tissue protection remains a central question for future work.

## MATERIALS AND METHODS

### Chemicals and reagents

Berbamine dihydrochloride (Sigma, 547190), tetrandrine (Santa Cruz, sc-201492), isotetrandrine (Santa Cruz, sc-200869), cepharanthine (MedChemExpress, HY-N6972), remdesivir (MedChemExpress, HY-104077), and N-acetylcysteine (NAC; Adamas Life, 70601J) were dissolved in dimethyl sulfoxide (DMSO; Adamas Life, 75927W) and stored at −20 °C. Working solutions were prepared in pre-warmed culture medium, and the final DMSO concentration was 0.1% (v/v) in all in vitro conditions, including vehicle controls. For animal studies, berbamine and remdesivir were formulated in PBS, and control animals received PBS.

### Cell lines, viruses and culture

Murine 17Cl-1 Cell Line (derived from 3T3 cells) (NR-53719) and immortalized bone marrow-derived macrophage (iBMDM; NR-9456) cell lines were supplied through BEI Resources. H1299 cells (CRL-5803), Vero cells (CCL-81), MHV-A59 (VR-764), HCoV-229E (VR-740), and HCoV-OC43 (VR-1558) were obtained from ATCC. Cells were maintained in Dulbecco’s modified Eagle’s medium (DMEM; Gibco, C11965500BT) (17Cl-1, iBMDM, Vero) or RPMI-1640 (Gibco, C11875500BT) (H1299) supplemented with 10% fetal bovine serum (FBS; Gibco, A5256701) and 1% penicillin–streptomycin (Gibco, 15140122) at 37 °C and 5% CO₂ unless specified. All cell lines were routinely tested for mycoplasma contamination and used within 10 to 15 passages after thawing.

MHV-A59 was propagated in 17Cl-1 cells at an MOI of 0.01 and harvested when cytopathic effect was evident. HCoV-OC43 and HCoV-229E were propagated in H1299 cells at an MOI of 0.01. Stocks were titered by TCID₅₀ assay on the respective cell lines (17Cl-1 for MHV-A59; H1299 for HCoV-OC43 and HCoV-229E), and TCID₅₀ was calculated by the Reed–Muench method. MHV-A59 titers were converted to PFU/mL using the Poisson-based approximation PFU = 0.7 × TCID₅₀, and HCoV titers are expressed as TCID₅₀/mL.

### Antibodies

The following antibodies and reagents were used: anti-MHV-A59 NSP9 (Rockland, #200-301-A56), anti-β-actin (Proteintech, #66009-1-Ig), anti-GAPDH (Proteintech, #60004-1-Ig), anti-MHV-N (a gift from Dr. Lihong Huang, South China Agricultural University), DAPI (Beyotime, #C1006), anti-acetylated tubulin (Proteintech, #66200-1-Ig), anti-SARS-CoV-2 N (GeneTex, #GTX135361), anti-ACE2 (Proteintech, #21115-1-AP), and anti-fibrinogen gamma chain antibody (Proteintech, #15841-1-AP).

### RNA extraction and RT-qPCR

Cell samples were collected using the RNA extraction kit (Beyotime, R0026). Briefly, cells from the 24-well plate were washed twice with PBS, and then RNA extraction was performed according to the instruction manual. The concentration of RNA was measured with Nanodrop.

Tissue samples were collected from mice and then put into RNAiso Plus (Takara, #9108) to homogenize immediately for RNA extraction, according to the instruction manual. The concentration of RNA was measured with Nanodrop.

For RT-qPCR, 1 µg RNA was first transcribed with HiScript III 1st Strand cDNA Synthesis Kit (+gDNA wiper) (Vazyme, R312) according to the manufacturer’s protocol, and qPCR reactions were performed using ChamQ Universal SYBR qPCR Master Mix (Vazyme, Q711). Relative expression levels were normalized to 18s rRNA. Relative expression levels of target genes were calculated using the 2^−ΔΔCt^ method.

Primer sequences were obtained from published studies ^22,36–39^ and PrimerBank ^40^. All primer sequences and their sources, including PrimerBank IDs where applicable, are listed in Table 1.

**Table 1.**
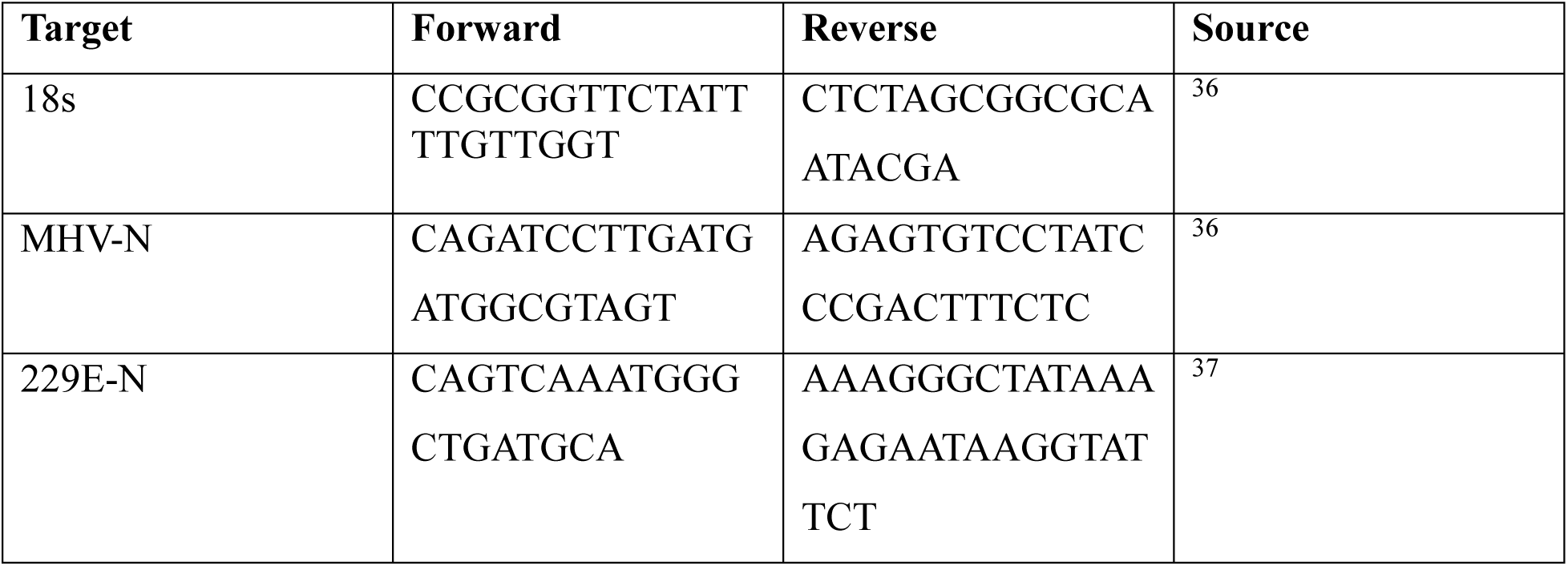
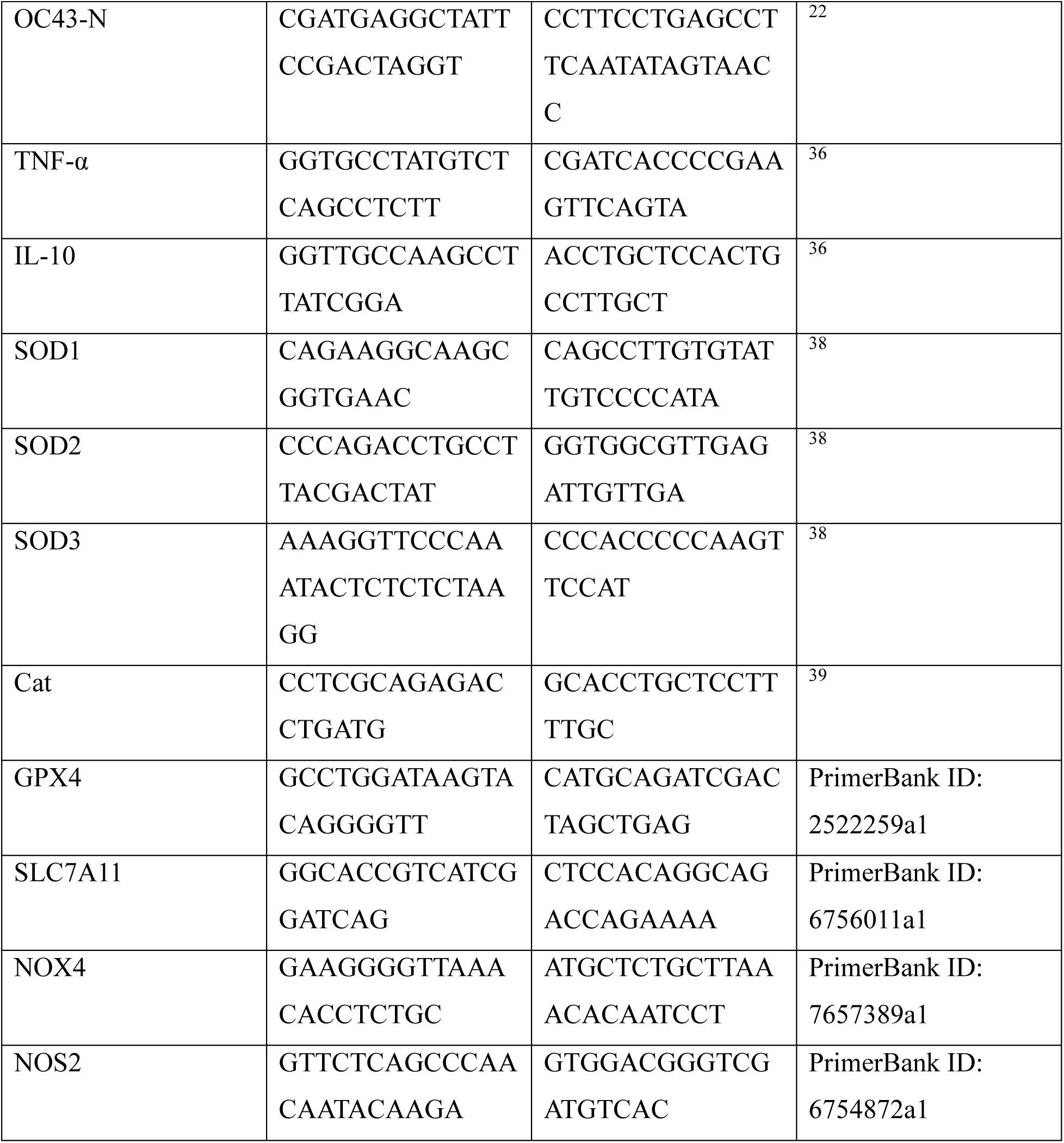
RT-qPCR primer sequences (shown in 5’-3’).

### Western blotting

Cells were lysed in lysis buffer with protease inhibitors, and protein concentration was determined by Bradford Assay (Bio-Rad Protein Assay Dye, 5000006; absorbance at 595 nm). Proteins were separated by SDS-PAGE, then transferred onto PVDF membranes (Millipore, IPVH00010). Membranes were blocked with 5% bovine serum albumin (BSA) in TBST (TBS buffer containing 0.1% Tween-20) for 1 h at RT, then incubated with primary antibodies overnight at 4°C, washed with TBST (3 × 5min), and incubated with HRP-conjugated secondary antibodies (Jackson ImmunoResearch Laboratories) for 2 h at RT. Detection was performed using chemiluminescence substrates (Epizyme Biotech, SQ202) and imaged with ChemiDoc (Bio-Rad).

### Cytotoxicity assay

Cells were seeded in 96-well plates and then treated with different concentrations of berbamine dihydrochloride, tetrandrine, isotetrandrine, or cepharanthine for 48 h. Vehicle was 0.1% DMSO (v/v). Cells were then treated with CCK8 kit (Adamas life, C8022) for 2 h according to the manufacturer’s instructions, and absorbance was read at 450 nm via a microplate reader. Viability was normalized to vehicle control. The half-maximal cytotoxicity concentration (CC_50_) was calculated using four-parameter nonlinear regression via GraphPad Prism 8.

### Antiviral activity assays and IC₅₀ determination

H1299 cells (HCoV-OC43 and HCoV-229E) and 17Cl-1 or iBMDM cells (MHV) were seeded in 12-well plates and pretreated with berbamine or its analogs at the indicated concentrations for 3 h. Cells were then infected with HCoV-OC43, HCoV-229E, or MHV at an MOI of 0.1 for 1 h at 37 °C. The inoculum was removed, and cells were maintained in fresh medium containing the same concentrations of compound or vehicle (0.1% DMSO). At 24 h after infection, cells were lysed, and total RNA was extracted. Viral N RNA levels were quantified by RT-qPCR, normalized to 18S rRNA, and expressed relative to DMSO-treated infected controls. IC₅₀ values were calculated by four-parameter nonlinear regression in GraphPad Prism 8.

### Animals

All animal procedures were approved by the Animal Research Ethics Sub-Committee of City University of Hong Kong and the Department of Health, Hong Kong SAR Government (approval no. A-0502). Female C57BL/6 mice (4–6 weeks old, 18–22 g) were obtained from the Laboratory Animal Research Unit, City University of Hong Kong. Mice were acclimated for at least 1 week before experiments and housed at a maximum of five animals per cage under controlled conditions (23 ± 3 °C; 12-h light/12-h dark cycle), with ad libitum access to food and water. Cages were changed weekly, and animals were observed at least twice daily.

### Anti-MHV effects of berbamine in mice

Mice were intranasally infected with 500 plaque-forming units (PFU) of mouse hepatitis virus (MHV) in a total volume of 10 µL. In the pretreatment experiment (Figure S3), mice received berbamine (15 mg/kg, intraperitoneally [i.p.], twice daily), remdesivir (20 mg/kg, i.p., once daily), both agents in combination, or vehicle (PBS), starting 1 day before infection (day −1) and continuing through day 5 post-infection (dpi). Animals were monitored through day 13 (n = 7 per group). In the post-infection treatment experiment (Figure 3), mice received berbamine (25 mg/kg, i.p., twice daily), remdesivir (20 mg/kg, i.p., once daily), both agents in combination, or vehicle (PBS), starting 1 h after infection and continuing through 5 dpi. Animals were monitored through day 15 (n = 7 per group).

Body weight and clinical signs were recorded daily until the humane endpoint (body weight <75% of baseline) or the scheduled experimental endpoint was reached. Mice were euthanized by cervical dislocation. Liver tissues were collected at 5 dpi (n = 3 per group, from the same cohort) and at the respective endpoints (approximately 6 dpi for vehicle-treated mice and 15 dpi for surviving treated mice).

### Berbamine tolerability study

To assess tolerability, mice received berbamine (30 or 50 mg/kg, prepared in PBS) or vehicle (PBS) by i.p. injection once daily for 28 consecutive days (vehicle control, n = 5; berbamine, n = 6). Body weight was measured twice weekly. At the end of treatment, the liver, lungs, kidneys, stomach, heart, and spleen were collected and weighed. The organ index was calculated as organ weight/body weight × 100%.

### Blood collection and serum/plasma biochemistry

Following the 28-day tolerability study, mice were terminally anesthetized, and blood was collected by intracardiac puncture using 29-gauge insulin needles. For serum preparation, blood was allowed to stand at room temperature until separation was observed; the upper serum fraction was transferred to a fresh tube and stored at 4 °C. For plasma preparation, 20 µL of blood was mixed with 20 µL of EDTA and kept on ice.

Serum ALP, ALT, and AST, and plasma BUN, were measured as indicators of hepatic and renal toxicity using colorimetric assay kits (Nanjing Jiancheng Bioengineering Institute; ALP, A059-2-2; ALT, C009-2-1; AST, C010-2-1; BUN, C013-2-1), according to the manufacturer’s instructions. Samples were assayed in triplicate in 96-well microplates. For ALP analysis, serum was incubated with buffer and substrate matrix solution at 37 °C for 15 min, followed by addition of chromogenic reagent; absorbance was measured at 520 nm. For ALT and AST, prewarmed serum was incubated with the respective substrate matrix solution at 37 °C for 30 min, followed by 2,4-dinitrophenylhydrazine at 37 °C for 20 min. The reaction was stopped and color developed by addition of 0.4 mol/L NaOH, and absorbance was measured at 510 nm after 15 min at room temperature. For BUN, plasma was incubated with buffered enzyme solution at 37 °C for 10 min, followed by phenolic developer and alkaline sodium hypochlorite solutions at 37 °C for another 10 min; absorbance was measured at 640 nm.

### Histology and immunohistochemistry

Liver tissues were fixed in 10% neutral-buffered formalin for 24 h, embedded in paraffin, and sectioned at 5 µm. Sections were deparaffinized in xylene for 5 min and rehydrated through graded ethanol (100%, 100%, 95%, 80%, 70%, and 50%; 5 min each). For hematoxylin and eosin (H&E) staining, sections were stained using the Hematoxylin and Eosin Staining Kit (Beyotime, C0105S). Sections were incubated with hematoxylin for 2 min, rinsed with distilled water for 1 min, differentiated in acid alcohol for 2 s, rinsed with distilled water for 10 min, and stained with eosin for 1 min. Sections were then dehydrated in 100% ethanol (three changes, 5 min each), cleared in xylene for 5 min, and mounted for microscopy.

For immunohistochemistry (IHC), heat-induced antigen retrieval was carried out in 10 mM citrate buffer containing 0.05% Tween 20 (pH 6.0). Sections were permeabilized for 10 min in PBS containing 0.2% (w/v) gelatin and 0.25% (w/v) Triton X-100 and blocked with 5% bovine serum albumin (BSA) for 60 min at room temperature. Sections were incubated overnight at 4 °C with anti-fibrinogen γ-chain antibody (1:500; Proteintech, 15841-1-AP), followed by horseradish peroxidase-conjugated anti-rabbit secondary antibody (1:400; Jackson ImmunoResearch Laboratories) for 30 min at room temperature. Signal was developed using the ImmPACT DAB Substrate Kit, Peroxidase (HRP) (Vector Laboratories, SK-4105). Sections were mounted, and images were acquired using a Nikon Eclipse Ni-E microscope.

### Primary murine hepatocyte isolation and purification

Primary murine hepatocytes were isolated from C57BL/6 mice by a two-step collagenase perfusion followed by Percoll purification, as described previously ^41^, with no modifications. Briefly, mice were anesthetized, and livers were perfused with perfusion buffer (Ca²⁺/Mg²⁺-free HBSS without phenol red, supplemented with 0.5 mM EDTA and 25 mM HEPES), followed by digestion with Liberase (Sigma-Aldrich, 05401127001; 25 μg/mL in digestion buffer (HBSS with Ca^2+^, Mg^2+^ and phenol red, supplemented with 25mM HEPES)). Hepatocytes were purified using Percoll solution (Biorigin, BN31708), and cell viability was assessed using trypan blue. Cells were seeded at 4 × 10^5^ cells/well in collagen-coated (Adamas Life, C8513) 6-well plates in low-glucose DMEM (Adamas Life, C8014) supplemented with 5% FBS and 1% penicillin–streptomycin. After 3 h, unattached cells were removed by washing, and the medium was replaced with William’s E medium (Gibco, 12551032) supplemented with 2 mM glutamine (Adamas Life, C8151) and 1% penicillin–streptomycin. The adherent hepatocytes were then used for compound treatment and virus infection.

### Infection and drug treatment of primary hepatocytes and iBMDMs

Primary hepatocytes were pretreated with berbamine (10 µM) or vehicle (0.1% DMSO) for 3 h and infected with MHV-A59 at an MOI of 0.1 (0.1 and 0.5 for Fig. S4) for 1 h at 37 °C. The inoculum was then removed, and cells were maintained in medium containing berbamine or vehicle until harvest at 18 h post-infection (8 and 18 h for Fig. S4). For NAC experiments (Fig. 5K), cells were treated with NAC (2.5, 5, 10, and 20 mM) for 3 h before infection and maintained in NAC-containing medium until harvest at 18 h. iBMDMs were pretreated with berbamine (5 µM) or vehicle for 3 h and infected with MHV-A59 at an MOI of 0.1 as described in “Antiviral activity assays and IC₅₀ determination”, and cells were harvested at 24 h post-infection (Fig. 4C,D). RNA extraction, RT-qPCR, and Western blotting were performed as described above.

### ROS level by fluorescence imaging and analysis

Intracellular ROS were measured with the CM-H₂DCFDA ROS Assay Kit (Invitrogen, C6827) according to the manufacturer’s instructions. Primary murine hepatocytes were seeded in collagen-coated 6-well plates at 4 x 10^5^ cells/well. At 3 h after seeding, cells were pretreated with berbamine (10 µM) or vehicle (0.1% DMSO) for 3 h, and then mock-infected or infected with MHV at an MOI of 0.1 for 1 h at 37 °C, followed by removal of inoculum and maintenance in medium with or without berbamine for a total of 18 h. Cells were washed three times with HBSS and incubated with 5 µM CM-H₂DCFDA for 1 h at 37 °C, protected from light. After three further HBSS washes, live-cell images were immediately acquired on a Nikon Eclipse Ni-E fluorescence microscope through the FITC channel using identical exposure and gain settings across groups. Images were analyzed in Fiji ImageJ software, and fluorescence was quantified as integrated density (IntDen) from 5 randomly selected fields per condition after background subtraction.

### Primary human bronchial epithelial cell (HBEC) culture

This study was approved by the Ethics Committee of the Second Affiliated Hospital of Chongqing Medical University, China (2023, Case No.56). Written informed consent was obtained from all participants, and the study complied with the Declaration of Helsinki. HBECs were derived from 5 donors who underwent bronchoscopy or lung resection and were cultured according to previously described protocols ^42,43^. In brief, the specimens were incubated overnight at 4°C with 1.5 mg/mL pronase (Roche, Basel, Switzerland). The resulting cell suspension was spun at 400 × g for 10 min at 4°C, and the resulting pellet was treated with DNase solution (Sigma, DN25) for 5 min on ice, followed by another centrifugation step (400 × g, 10 min, 4°C). To eliminate contaminating fibroblasts, the cell pellet was suspended in DMEM/F12 (Gibco, 10565018) supplemented with 10% FBS and left for 3–4 h; the supernatant, enriched for epithelial cells, was then harvested and plated onto collagen-coated Transwell inserts (Corning, 3379) containing PneumaCult-Ex Plus medium (STEMCELL Technologies, Canada). Once the cells reached confluence, the medium in the basal chamber was switched to PneumaCult-ALI medium (STEMCELL Technologies) to generate an air–liquid interface, and the cultures were kept under ALI conditions for a further 20 days.

### Viral infection of HBECs and drug treatment

Prior to infection, the apical surface of HBECs was washed with PBS to remove mucus. Cells were then inoculated apically with SARS-CoV-2 at 2 MOI and incubated at 37°C for 2 h, after which residual inoculum was removed by washing. For drug treatment, the basal medium was replaced with PneumaCult-ALI medium containing berbamine (10 µM), remdesivir (1 µM), both compounds, isotetrandrine (10 µM), or vehicle (0.1% DMSO) 2 h before infection and replenished with fresh drug-containing medium following inoculum removal. Cultures were fixed at 48 h post-infection. This experimental procedure was used for the assays shown in Figures 1B–E and S1B–D. SARS-CoV-2 isolates (Wuhan 2020XN4276/vero-E6/V5 and Omicron BA.5 GDPCC 2.00303/vero-E6/V4) were obtained from the Guangdong Provincial Center for Disease Control and Prevention. This experiment involving SARS-CoV-2 was conducted in the BSL-3 facility at the Guangdong Provincial Center for Disease Control and Prevention.

### Immunofluorescence staining of HBECs

For fixation, Transwell® inserts were submerged in ice-cold methanol and kept at −20°C overnight. The membranes were then blocked with 3% bovine serum albumin (BSA) in PBS for 1 h at room temperature (RT), followed by incubation with primary antibodies for 2 h at RT. After three consecutive 5 min PBS rinses, the samples were exposed to fluorophore-conjugated secondary antibodies for 1.5 h at RT and rinsed again (3 × 5 min PBS). Nuclei were counterstained with 4,6-diamidino-2-phenylindole (DAPI) for 5 min at RT, washed with PBS, and the membranes were mounted in liquid mounting medium under a coverslip. Images were acquired on a LEICA TCS SP6 Confocal microscope using identical settings across groups. SARS-CoV-2 N-protein fluorescence was quantified in Fiji ImageJ software as integrated density from 3 fields per insert and expressed as a percentage of the infected vehicle control.

### Viral plaque reduction assays

Vero cells were seeded in 24-well plates and pretreated with berbamine (20 µM) or vehicle control (0.1% DMSO, v/v) for 4 h in DMEM supplemented with 2% FBS. Cells were then inoculated with SARS-CoV-2 at 0.0001 MOI for 1 h. Following removal of the inoculum, cells were overlaid with 0.5 mL of DMEM containing 1.2% cellulose, GlutaMAX, non-essential amino acids (Thermo Fisher Scientific), FBS, and either berbamine (20 µM) or vehicle control. Plates were incubated at 33°C with 5% CO₂ for 72 h. Cells were subsequently fixed with 10% formaldehyde and stained with 0.1% crystal violet in 20% methanol, followed by plaque enumeration, as previously described ^44^. This experimental procedure was used for the assays shown in Figures 1A and S1A and was conducted under BSL-3 containment in the PC3 facility of the Faculty of Medical and Health Sciences at the University of Auckland, under biosafety approval BSC2847. The SARS-CoV-2 isolates used in this experiment: Wuhan D614G, Delta NZ/21MV0256/2021, Mu NZ/CHCH/1673/2021, and Omicron B.1.1.529 OM-1, were kindly provided by ESR New Zealand and the University of Otago PC3 facility, New Zealand.

### Statistical analysis

Data are presented as mean ± SD. The unit of replication is specified in each figure legend. Comparisons between two groups were performed using an unpaired two-tailed t-test. Comparisons among more than two groups were performed by one-way ANOVA followed by Tukey’s multiple-comparisons test. Survival curves were estimated by the Kaplan–Meier method and compared using the log-rank (Mantel–Cox) test. IC₅₀ and CC₅₀ values were calculated by four-parameter nonlinear regression. P < 0.05 was considered statistically significant. Analyses were performed in GraphPad Prism 8.

## ACKNOWLEDGMENTS

We thank members of Yue lab for their advice on preparing this manuscript. This work was supported by NSFC (32570826), Jiangsu Provincial Natural Science Foundation (BK20251832), Kunshan Shuang Chuang Grant (kssc202302073), Suzhou Innovation and Entrepreneurship Leading Talent Program (ZXL2024337), Guangdong Basic and Applied Basic Research Foundation (2023A1515010748), and Innovation and Technology Fund of Hong Kong (GHP/097/20GD)

---

**Figure S1.**
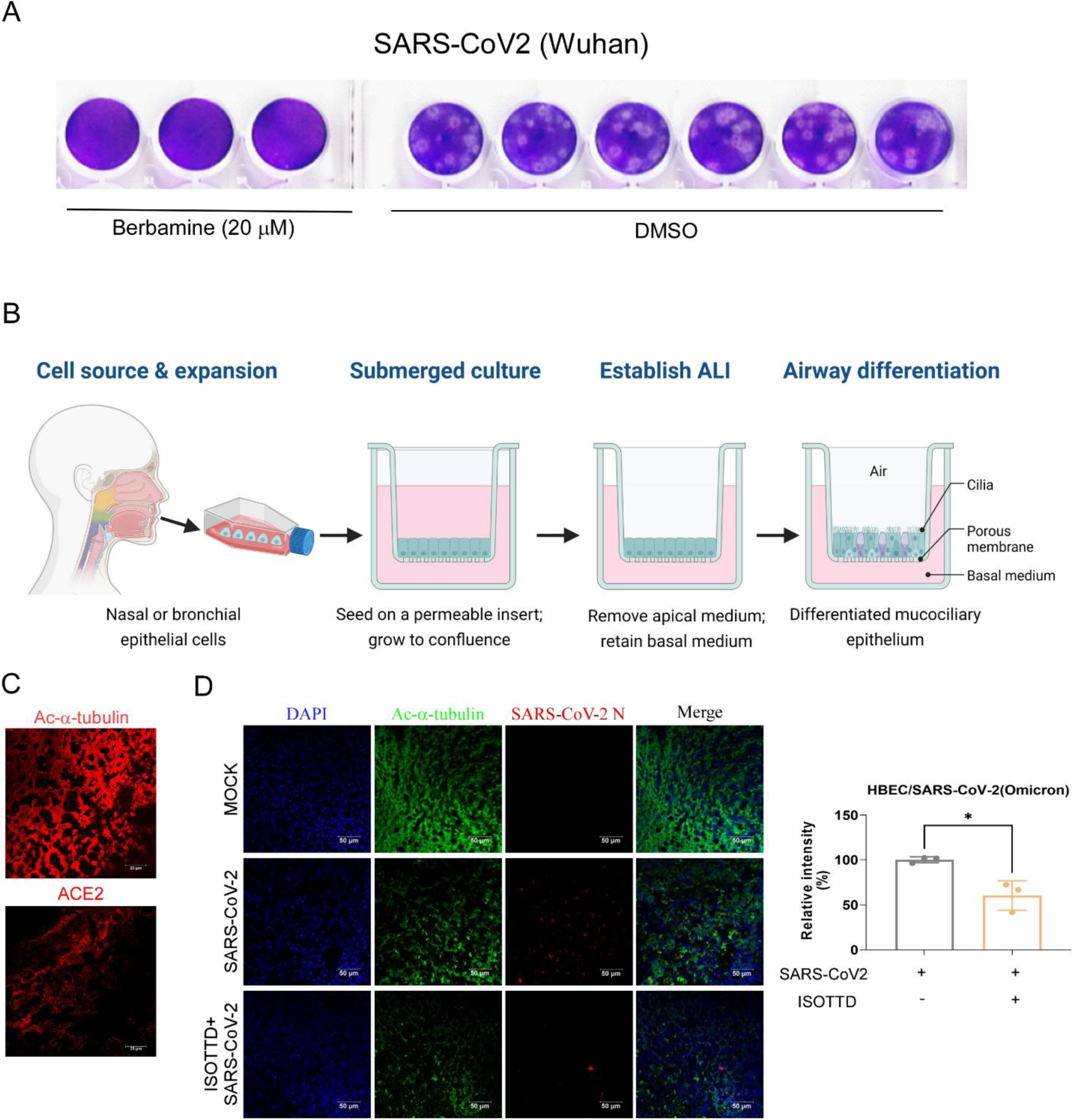
Supporting plaque assays, characterization of differentiated airway epithelial cultures, and antiviral activity of isotetrandrine. (A) Representative plaque assay images of Wuhan strain-infected Vero cells treated with berbamine (20 μM) or DMSO vehicle. (B) Schematic illustrating the establishment of differentiated primary HBEC cultures at an ALI. Nasal or bronchial epithelial cells are expanded, seeded onto permeable inserts, and grown to confluence under submerged conditions. Apical medium is then removed while basal medium is retained to promote mucociliary differentiation. (C) Representative immunofluorescence images showing acetylated α-tubulin and ACE2 expression in differentiated HBECs. Scale bars, 25 μm. (D) Representative immunofluorescence images and quantification of SARS-CoV-2 N-protein fluorescence in Omicron-infected primary HBEC cultures treated with or without isotetrandrine (ISOTTD) (10 μM). Mock-infected cultures served as a negative control. Nuclei, ciliated cells, and viral antigen were visualized using DAPI (blue), acetylated α-tubulin staining (green), and N-protein staining (red), respectively. Fluorescence intensity is expressed as a percentage of the infected vehicle control. Scale bars, 50 μm. *P < 0.05 for the indicated comparison.

**Figure S2.**
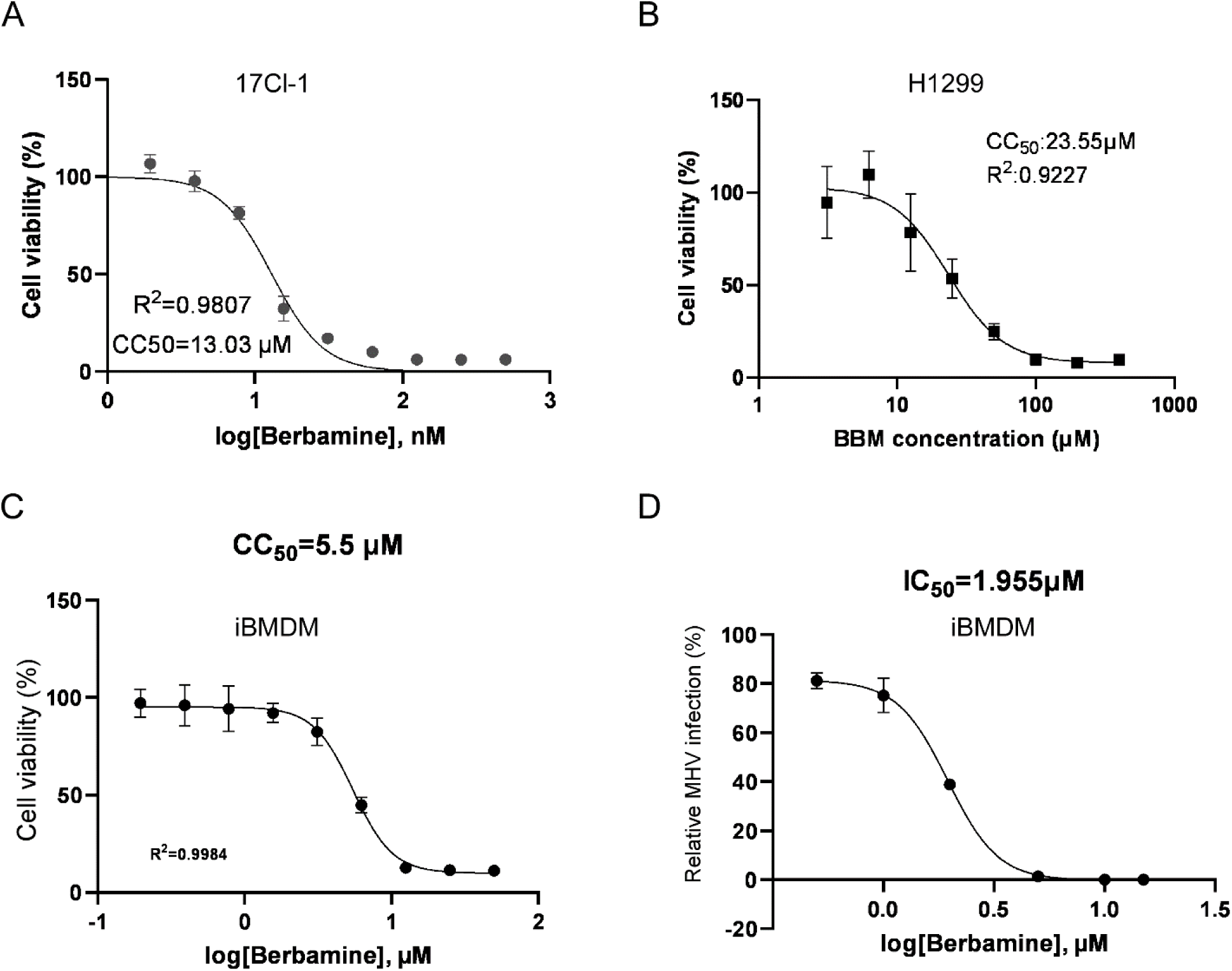
Berbamine cytotoxicity in different cellular models and antiviral activity in macrophages. (A–C) Concentration–response curves showing cell viability following berbamine treatment in 17Cl-1 cells (A), H1299 cells (B), and iBMDMs (C). Viability is expressed as a percentage of vehicle control. Estimated CC₅₀ values were 13.03, 23.55, and 5.5 μM, respectively. (D) Concentration–response curve for berbamine against MHV infection in iBMDMs, with an estimated IC₅₀ of 1.955 μM. Infection levels are expressed as percentages of the infected vehicle control. R² values are indicated where shown.

**Figure S3.**
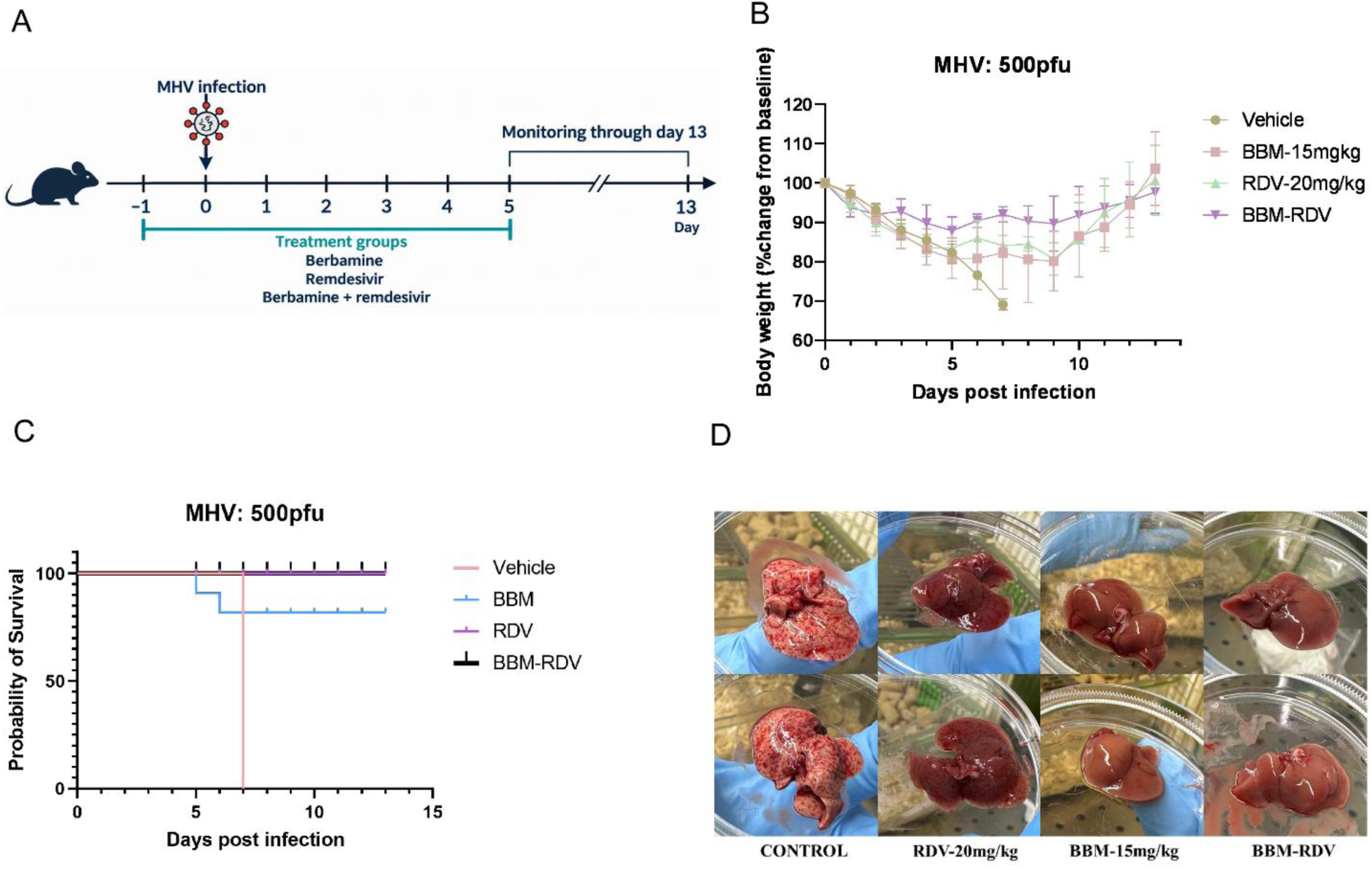
Berbamine pretreatment protects mice against MHV-associated mortality and liver injury. (A) Experimental timeline. Mice were treated with vehicle, berbamine (BBM; 15 mg/kg), remdesivir (RDV; 20 mg/kg), or BBM + RDV, beginning one day before intranasal challenge with 500 PFU of MHV and continuing through day 5. Animals were monitored through day 13. (B) Body weight expressed as a percentage of baseline. Measurements after deaths reflect surviving animals. (C) Kaplan–Meier survival curves for the indicated groups. (D) Representative gross liver images from vehicle-treated mice (control) and mice receiving the indicated treatments.

**Figure S4.**
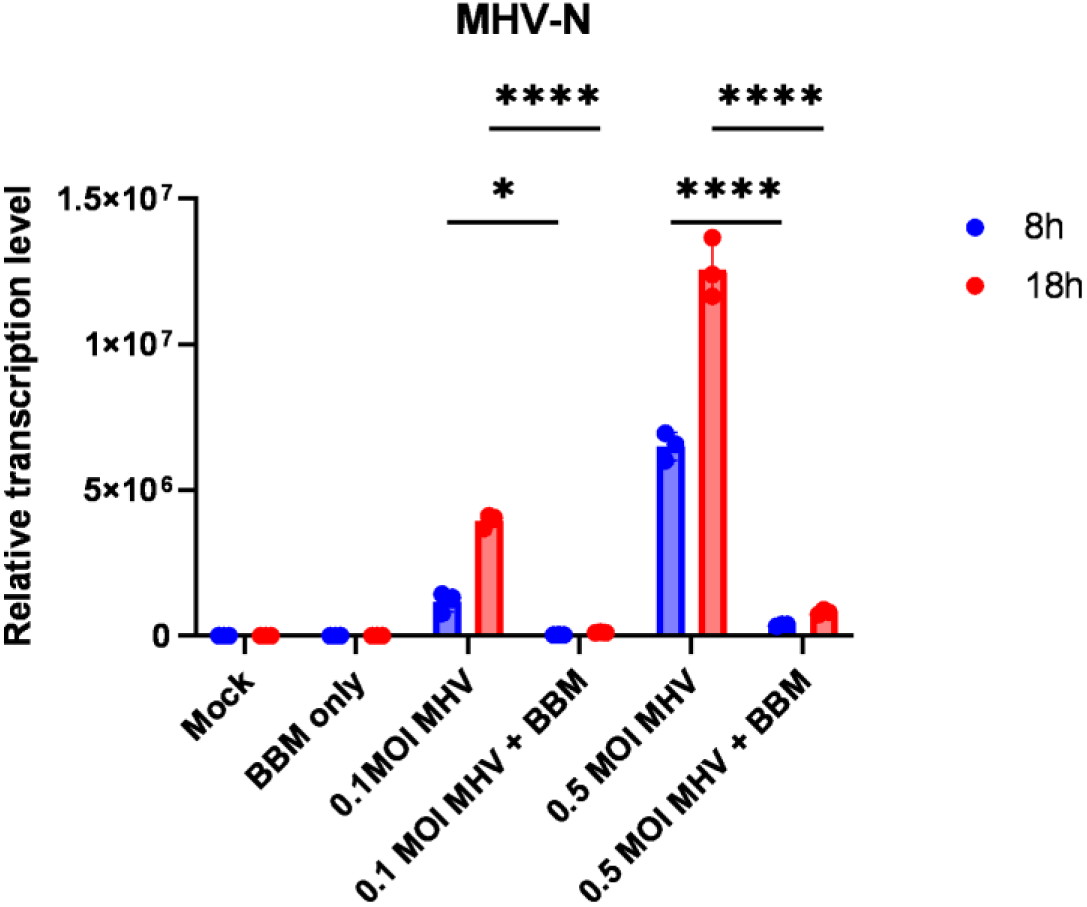
Berbamine reduces MHV RNA abundance in primary hepatocytes at different infection doses and time points. Relative abundance of MHV-N RNA in primary hepatocytes infected with MHV at an MOI of 0.1 or 0.5, with or without berbamine (BBM) treatment, and collected at 8 h (blue symbols) or 18 h (red symbols) after infection. Mock-infected and BBM-only cultures served as controls. Data are presented as mean ± SD from three independent biological experiments, each performed in triplicate. Statistical significance was determined by one-way ANOVA. *P < 0.05; ***P < 0.0001 for the indicated comparisons.

**Figure S5.**
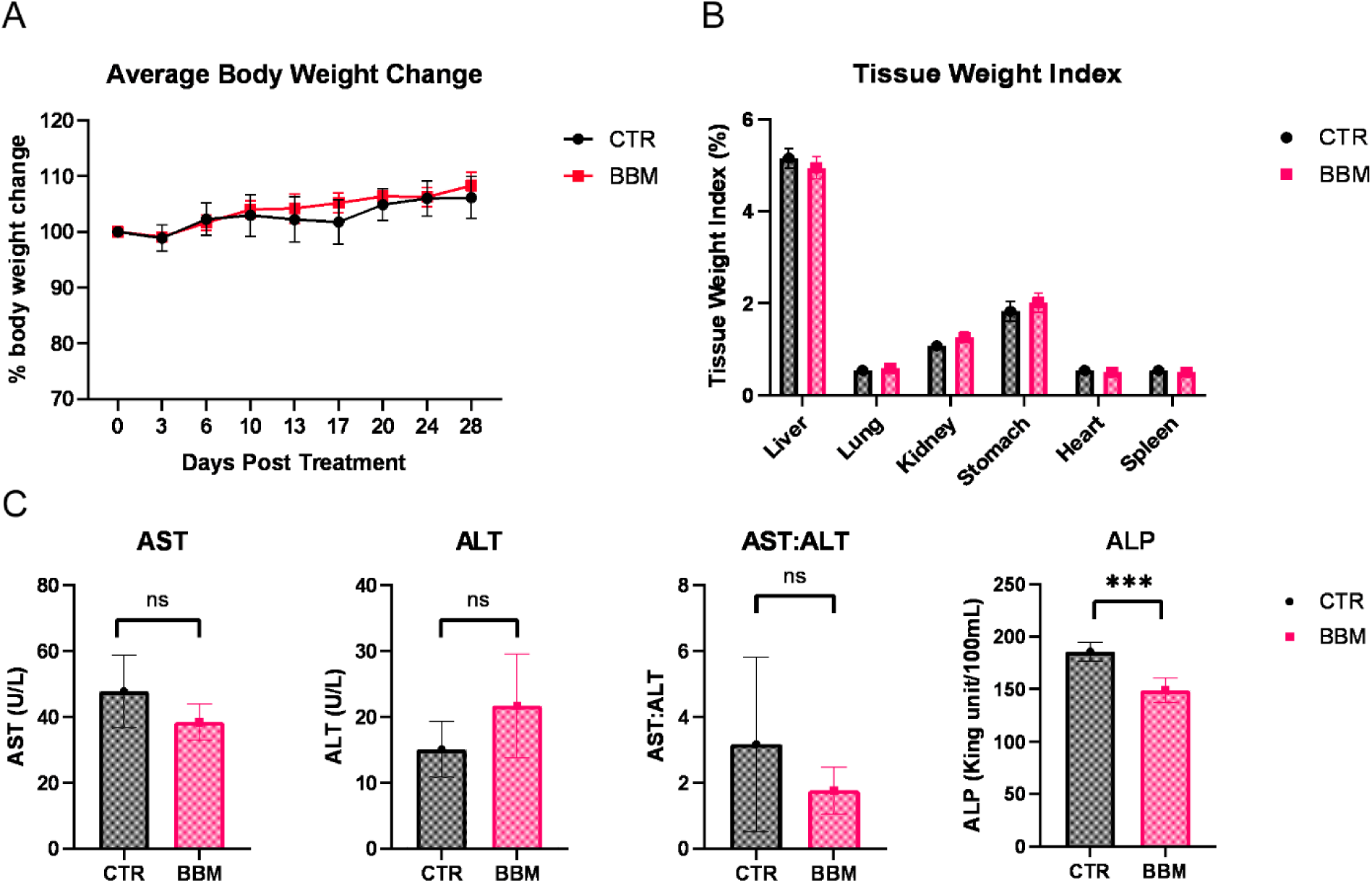
Tolerability assessment of berbamine at 30 mg/kg in mice. Mice received berbamine (BBM; 30 mg/kg) or PBS (CTR) by intraperitoneal injection once daily for 28 days. (A) Body weight, expressed as a percentage of baseline, during the 28-day observation period; body weight was measured twice a week. (B) Organ weight indices of the liver, lung, kidney, stomach, heart, and spleen, calculated as organ weight/body weight × 100%. (C) Serum levels of AST, ALT, the AST ratio, and ALP, measured after 28 days of treatment. Data are presented as mean ± SD (CTR, n = 5; BBM, n = 6). Groups were compared using an unpaired two-tailed t-test; ***P < 0.001; ns, not significant.

